# Dead Cell-derived Putrescine Instructs Dendritic Cell Efferocytosis

**DOI:** 10.64898/2026.12.09.772076

**Authors:** Chang Yoon Moon, Meriem Belabed, Manan Krishnamurthy, Jessica LeBerichel, Nader Yatim, Laszlo Halasz, Sreekumar Balan, Neil Yang, Alexis Saffon, Camillia Azimi, Kiki Jiang, Erick Helmeczi, Giang Pham, Miguel Quijado-Álamo, Jing Zhang, Mark R. Burns, Nicolas Vabret, Elvin Wagenblast, Mathieu Coppey, Joerg Buescher, Mirela Berisa, Miriam Merad, Daniel J. Puleston

**Author notes:** Equal contribution (Chang Yoon Moon, Meriem Belabed). Lead contacts (Miriam Merad, Daniel J. Puleston).

## Abstract

Cell death is a frequent and natural feature of tissues, but removal of cell corpses is vital to maintain normal tissue function and prevent unwanted inflammation and disease. Dead cell clearance, termed efferocytosis, is performed primarily by professional phagocytes like macrophages and dendritic cells (DCs). For DCs, dead cell procurement represents a major route for antigen acquisition that precedes antigen presentation and priming of the adaptive immune system, yet how DCs execute this vital function remains incompletely understood. Cellular metabolism also plays a key role in efferocytosis, where dying cell secreted metabolites can act as “find me” or danger signals, but whether released metabolic factors can instruct a dead cell’s subsequent engulfment remains less well described. Here, metabolomic profiling of the dead-cell secretome identified polyamine metabolism as a key pathway regulating efferocytosis in DCs. Pharmacological or genetic disruption of polyamine synthesis in dying cells significantly blunted their engulfment by DCs in vitro and in vivo and impaired DC trafficking to lymph nodes. Putrescine, but not spermidine or spermine, restored uptake of polyamine-depleted corpses, revealing a selective requirement for dead cell-derived putrescine. Tracking of fluorescent putrescine molecules revealed acquisition of corpse-derived metabolites by DCs in both cell contact-dependent and independent contexts. Blocking this metabolic communication through polyamine transport inhibition similarly blocked efferocytosis in DCs. Mechanistically, putrescine acquisition by DCs was necessary for efficient actin remodeling required for corpse engulfment. Interaction of DCs with polyamine-deficient dead cells failed to robustly engage Rac1 and Cdc42, central regulators of the cytoskeleton, which we linked to the mRNA binding protein HuR. Collectively, these findings identify dead cell-derived putrescine as a previously unrecognized metabolic determinant of DC efferocytosis, linking the metabolic state of dying cells to their capture by DCs.

## MAIN

Billions of cells turn over every day in an adult human body^1^, even in the absence of tissue injury. Essential for tissue homeostasis, the engulfment of dying cells, termed efferocytosis, is carried out primarily by professional phagocytes, such as macrophages and dendritic cells (DCs). Defective efferocytosis delays tissue repair^2^, promotes inflammation^3^ and has been linked with autoimmune disease^3,4^. Efferocytosis is a multistep process orchestrated by various cell-intrinsic and -extrinsic mechanisms. Dying cells release soluble “find me” signals that recruit and prime nearby phagocytes and expose “eat me” signals that facilitate tethering and engulfing of the corpse via interactions with specialized receptors on the efferocyte. Dying cells also undergo extensive metabolic remodeling and release metabolites that promote their recognition by phagocytes. Indeed, metabolic crosstalk during efferocytosis has been shown to be an important layer of regulation for macrophage efferocytosis.^5,6^. Yet, whether such metabolic communication similarly regulates DC efferocytosis remains unclear. Importantly, corpse engulfment is also a major mechanism by which DCs attain antigen that in turn facilitates antigen presentation ^7–9^. As such, deciphering the rules of DC efferocytosis can provide insight into their basic biology and the priming of adaptive immunity. Here, we investigated metabolic communication between dying cells and DCs, identifying a role for dead-cell-derived putrescine in DC efferocytosis.

To identify metabolites released from dying cells, we performed metabolomics on supernatants from live or UV-irradiated *Kras^G12D/+^ Trp53^-/-^* (KP) tumor cells using two complementary mass-spectrometry methods for broad metabolite coverage. Dying KP cells released a range of metabolites, with maleic acid, hypoxanthine, methionine sulfoxide and spermidine amongst the most enriched in dead-cell supernatants (**Fig. 1A,B**). Pathway analysis implicated several pathways, including pyrimidine, and arginine metabolism (**Fig. 1C**). To dissect whether these pathways contribute to dead cell engulfment by DCs, we pharmacologically inhibited a subset of the most differentially regulated pathways **(Fig. 1A-C** and **Fig. S1A**) before and during UV irradiation, then co-cultured those cells with DCs. This approach connected pyrimidine salvage and ornithine and polyamine synthesis to dead cell uptake by DCs (**Fig. 1D** and **S1A**). Given that ornithine, in addition to its role in the urea cycle, is also the major substrate for polyamine synthesis^10^, we decided to focus our investigation to the role of dead-cell-derived polyamines to DC efferocytosis.

**Fig. 1:**
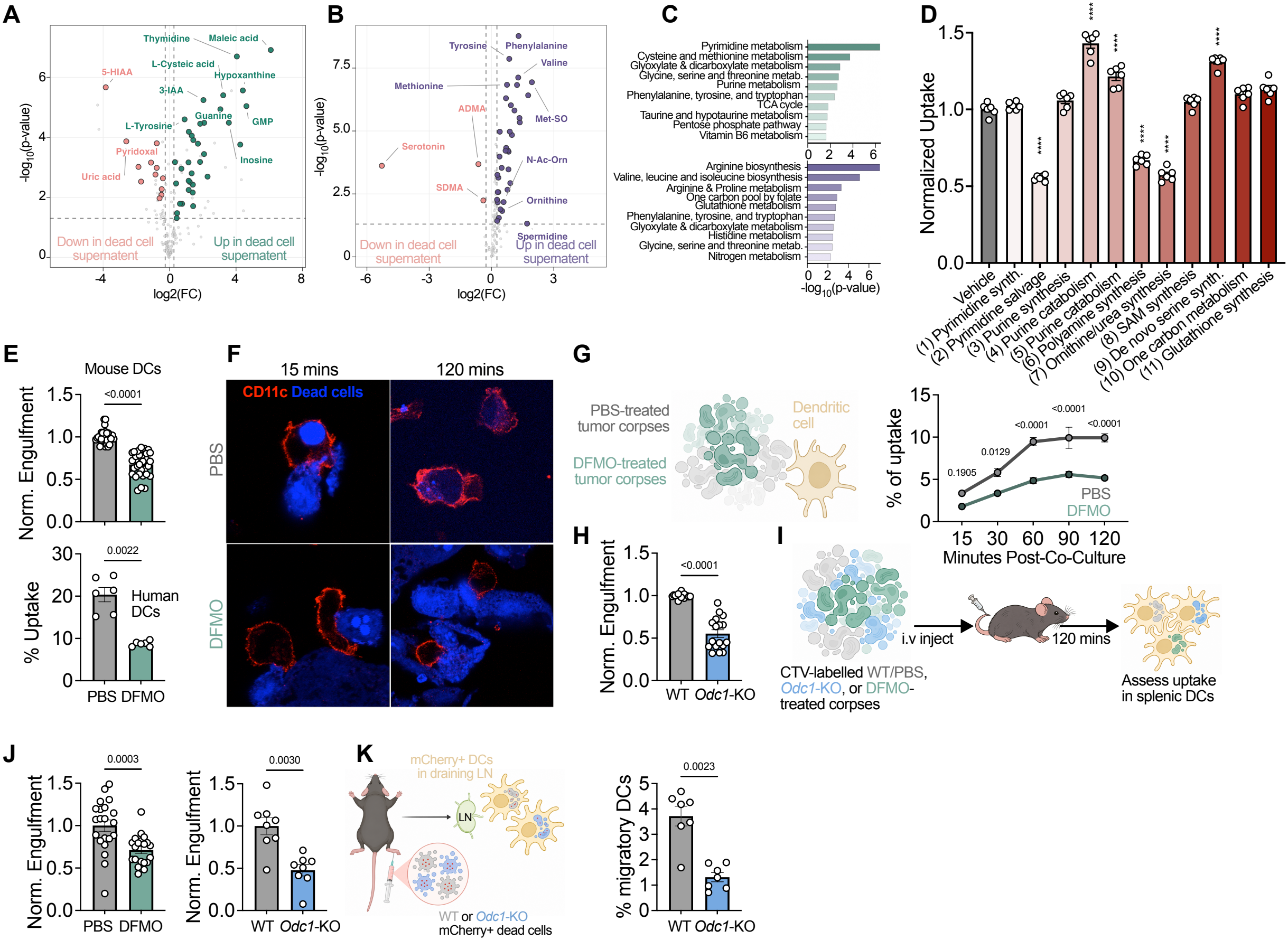
Polyamine availability in dying cells is required for their engulfment by dendritic cells. **A-B)** Volcano plots showing differentially abundant metabolites in supernatants from live and UV-irradiated Kras^G12D/+^ Tp53^−/−^ (KP) tumor cells, analyzed using two orthogonal mass spectrometry-based metabolomic approaches. **C)** Pathway enrichment analysis of metabolites differentially abundant between supernatants from live and UV-irradiated KP tumor cells for the metabolomic datasets shown in (A) (top) and (B) (bottom), respectively. **D)** Live KP tumor cells were treated with inhibitors targeting the indicated pathway for 8 h (more details in methods and Fig. S1A), exposed to UV irradiation, extensively washed and then incubated with DCs for 2 h. Dead-cell uptake was normalized to the control condition. **E)** mCherry+ or GFP+ or CTV-labelled KP corpses were pre-treated with vehicle (WT) or DFMO then co-cultured with murine DCs (top; pooled from 10 independent experiments) and cord blood-derived human DCs (bottom; 3 independent donors (2 replicates per donor)) for 2h. DC engulfment assessed by flow cytometry. **F)** Representative confocal fluorescence images of DCs incubated with WT or DFMO-treated dead KP cells for 15 min or 2 h. CD11c (red), dead cells (blue). **G)** Competitive uptake of vehicle (GFP+) and DFMO pre-treated corpses (NIR+) by DCs, quantified at the indicated time points after initiation of co-culture by flow cytometry. **H)** Engulfment of indicated CTV-labelled WT or *Odc1*-KO KP corpses by DCs 2h post co-culture as measured by flow cytometry (pooled from 6 independent experiments). **I)** Schematic of the in vivo dead-cell uptake assay. **J)** CTV-labeled WT, DFMO-treated (left panel; pooled from 3 independent experiments), or *Odc1*-KO dead cells (right panel; pooled from 2 independent experiments) were UV-irradiated and administered intravenously to C57BL/6 mice. Spleens were collected 2h after injection, and dead-cell uptake by splenic DCs was assessed by quantifying the frequency of CTV⁺ DCs by flow cytometry amongst total splenic DCs. **K)** Schematic of the experimental strategy (left panel). WT or *Odc1*-KO mCherry-OVA corpses were injected into the footpad, and DC migration to the draining lymph node was assessed 72 h later by quantifying mCherry⁺ migratory DCs of total LN DCs (right panel). Unless stated otherwise, data are presented as mean ± SEM and representative of at least three independent experiments. Statistical significance was determined by one-way ANOVA in **D** and **G** and two-tailed Mann Whitney tests in **E**, **H**, **J**, and **K**.

In independent experiments, blocking polyamine synthesis in dying cells with α-difluoromethylornithine (DFMO), which inhibits ornithine decarboxylase 1 (ODC1), the rate limiting enzyme in polyamine production^11^, reduced corpse engulfment in both human and mouse DCs (**Fig. 1E**). Confocal imaging confirmed uptake of untreated dead KP cells, but not of DFMO-pre-treated cells, despite close interaction of DCs with dead cells in both conditions (**Fig. 1F**). Furthermore, when vehicle and DFMO-treated corpses were placed in direct competition, DCs preferentially engulfed control corpses (**Fig. 1G**). To validate our findings with a genetic model, we used CRISPR-Cas9 to generate *Odc1*-KO KP cells (**Fig. S1B,C**). We confirmed that *Odc1*-KO cells produced less polyamines relative to control cells transduced with sgRNAs targeting non-coding regions of the mouse genome (**Fig. S1D**). Mirroring the effect of DFMO, uptake of *Odc1*-KO corpses by DCs was significantly reduced compared to controls (**Fig. 1H**).

Next, we questioned whether dead-cell-derived polyamines are required for DC efferocytosis *in vivo*. To test this, we administered either CTV-labelled DFMO-treated Jurkat cells or *Odc1*-KO KP cells to C57BL/6 recipient mice and examined their uptake in splenic DCs compared to controls (**Fig. 1I**). In concordance with our *in vitro* results, the frequency of CTV+ DCs was significantly reduced in mice that received DFMO-treated and *Odc1*-KO corpses (**Fig. 1J**). Next, we sought to explore the downstream consequences of impaired efferocytosis *in vivo.* An important consequence of corpse acquisition by DCs is their subsequent migration to the lymph node and engagement with T cells ^12–15^. To examine this, we injected mCherry-expressing control or *Odc1*-KO corpses into the footpad and quantified mCherry+ DCs in the local lymph node. The proportion of migratory DCs was significantly reduced in mice receiving DFMO-treated and *Odc1*-KO dead cells relative to control corpses (**Fig. 1K**). Together these data suggest that polyamine metabolism in dying cells is critical for their engulfment by DCs *in vitro* and *in vivo*.

We next assessed whether the lack of polyamines in dead cells affects downstream maturation of DCs that have managed to engulf polyamine-depleted dead cells. We exposed DCs to vehicle- and DFMO-treated corpses and assessed the expression of cell surface proteins associated with DC activation, focusing our analysis to DCs that had successfully engaged in corpse engulfment. We observed comparable expression of DC activation markers, including CD40, PD-L1 and CCR7, across groups, **(Fig. S1E)**, suggesting that lack of dead-cell-derived polyamines has limited impact on DC activation following successful corpse uptake.

We wondered whether loss of polyamine synthesis perturbs the execution of cell death itself, thereby preventing efficient dead cell recognition and engulfment. Following irradiation, WT and *Odc1*-KO KP cells externalized phosphatidylserine (PS) to a similar extent, as measured by Annexin V staining and displayed comparable surface calreticulin (**Fig. 2A**), indicating that polyamine-deficient corpses retain intact expression of pro-phagocytic ligands^16^. The secreted alarmin HMGB1 was significantly elevated in *Odc1*-KO cultures (**Fig. 2B**), whereas adenine nucleotides, which act as find-me signals for phagocytes^17^, accumulated in the supernatant to similar concentrations across genotypes (**Fig. 2C** & **S1F**). Expression of the “don’t eat me” signals CD47 and CD24^18^, negative regulators of engulfment, was reduced on *Odc1*-KO KP corpses (**Fig. 2D**). These data indicate loss of polyamine production impairs neither the induction of cell death nor the display of signals that promote engulfment.

**Fig. 2:**
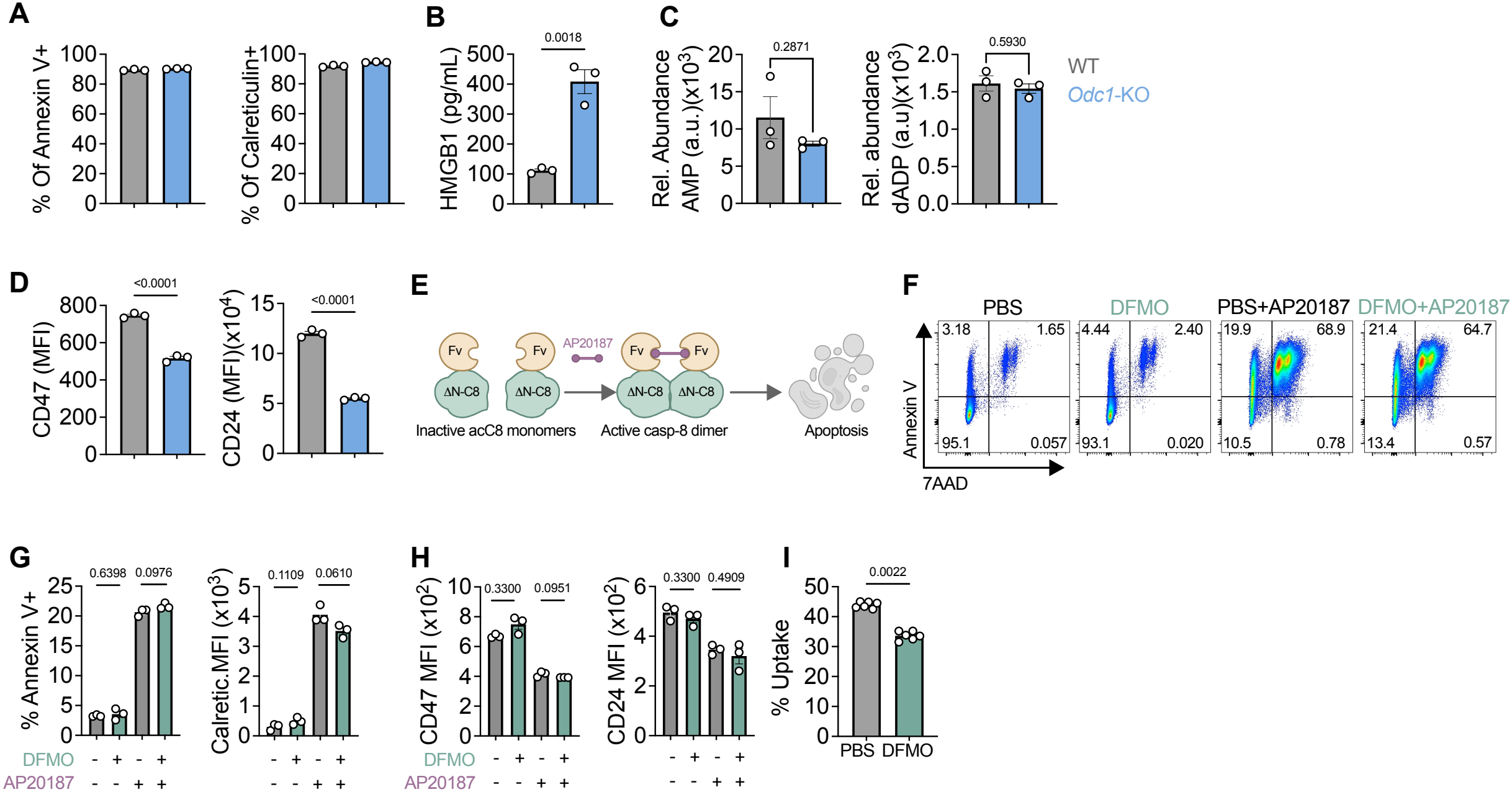
Polyamine deficiency does not compromise cell death induction or dead-cell phagocytic signals. **A)** WT or *Odc1*-KO KP cells were UV irradiated and incubated for 16 hours and were assessed via flow cytometry for expression of annexin V (left) and calreticulin (right). **B**) ELISA-based quantification of HMGB1 and **C**) Relative abundance of AMP and dADP in supernatants of WT or *Odc1*-KO cells 16 hours post-UV-irradiation. **D**) Expression of CD47 and CD24 in UV-irradiated cells assessed via flow cytometry. **E)** Induction of cell death through dimerizer (AP20187)-induced activation of Caspase-8. 3T3-CASP8 cells were pre-treated for at least 6 hours with vehicle or DFMO prior to exposure with the dimerizer. 16 hours post-dimerizer treatment, cells were assessed for **F)** Annexin V staining, **G)** calreticulin and **H)** CD47 and CD24 expression. Surface expression of calreticulin, CD47, and CD24 in untreated or DFMO-treated 3T3-CASP8 cells, before and after dimerizer-induced cell death shown as MFI. **I**) Flow cytometry-based quantification of dead-cell uptake by DCs fed untreated or DFMO-treated 3T3-CASP8 cells following dimerizer-induced cell death. Unless stated otherwise, data are presented as mean ± SEM and representative of at least three independent experiments. Statistical significance was determined by unpaired two-tailed Student’s t-tests for **B-D** and **G-I.**

We next considered whether impaired engulfment of polyamine-deficient dying cells might depend on the mode of cell death induction. UV exposure elicits a DNA damage response, ER stress, and a broad transcriptional stress program alongside apoptosis, any of which could plausibly be shaped by polyamine availability^19,20^. We therefore turned to a system in which apoptosis is triggered synchronously and independently of these responses. We utilized NIH 3T3 cells stably expressing a chimeric caspase-8 in which the death effector domains are replaced by an FKBP12-derived dimerization domain (herein referred to as 3T3-Casp8). Addition of the bivalent ligand AP20187 dimerizes the engineered caspase-8 and triggers apoptosis^21,22^ (**Fig. 2E**). AP20187 induced apoptosis to a comparable extent in control and DFMO-treated 3T3-Casp8 cells, as measured by Annexin V staining **(Fig. 2F**) and surface calreticulin (**Fig. 2G**). CD47 and CD24 expression was likewise unchanged (**Fig. 2H**). Importantly, within this orthogonal mode of cell death induction, engulfment of DFMO-pre-treated 3T3-Casp8 corpses was significantly reduced (**Fig. 2I**), mirroring observations with UV-induced cell death (**Fig. 1E**).

To ask whether a specific polyamine instructs DCs efferocytosis, we co-incubated UV-exposed WT and *Odc1*-KO KP cells with DCs in the presence or absence of individual polyamines. Engulfment of *Odc1*-KO dead cells was again reduced relative to controls, and this defect was rescued by exogenous putrescine, but not by spermidine or spermine (**Fig. 3A**), suggesting a specific role for putrescine in promoting DC efferocytosis. Interestingly, putrescine was one of the most enriched intracellular metabolites in dying cells compared to their live counterparts (**Fig. S1G**). To visualize the transfer of dead-cell-derived putrescine to DCs, we loaded KP cells with the fluorescent analogue BODIPY-putrescine, induced cell death, and incubated the corpses with DCs (**Fig. 3B**). BODIPY-putrescine was detected in DCs within 5 minutes of co-culture and accumulated thereafter (**Fig. 3C**). To address whether this metabolic crosstalk requires cell-to-cell contact, we repeated the co-culture in a transwell system. DCs acquired dead-cell-derived putrescine in both direct and transwell settings, although acquisition was greater during direct co-incubation (**Fig. 3D**), indicating that direct cell contact enhances but is not required for putrescine transfer. To assess whether putrescine transport by DCs governs efferocytosis, we pre-treated DCs with the polyamine transport inhibitor AMXT-1501^23,24^ before co-culture with dead KP cells (**Fig. 3E**). Blocking transport significantly reduced corpse engulfment (**Fig. 3F**), indicating that DC import of extracellular putrescine is required for efficient efferocytosis.

**Fig. 3:**
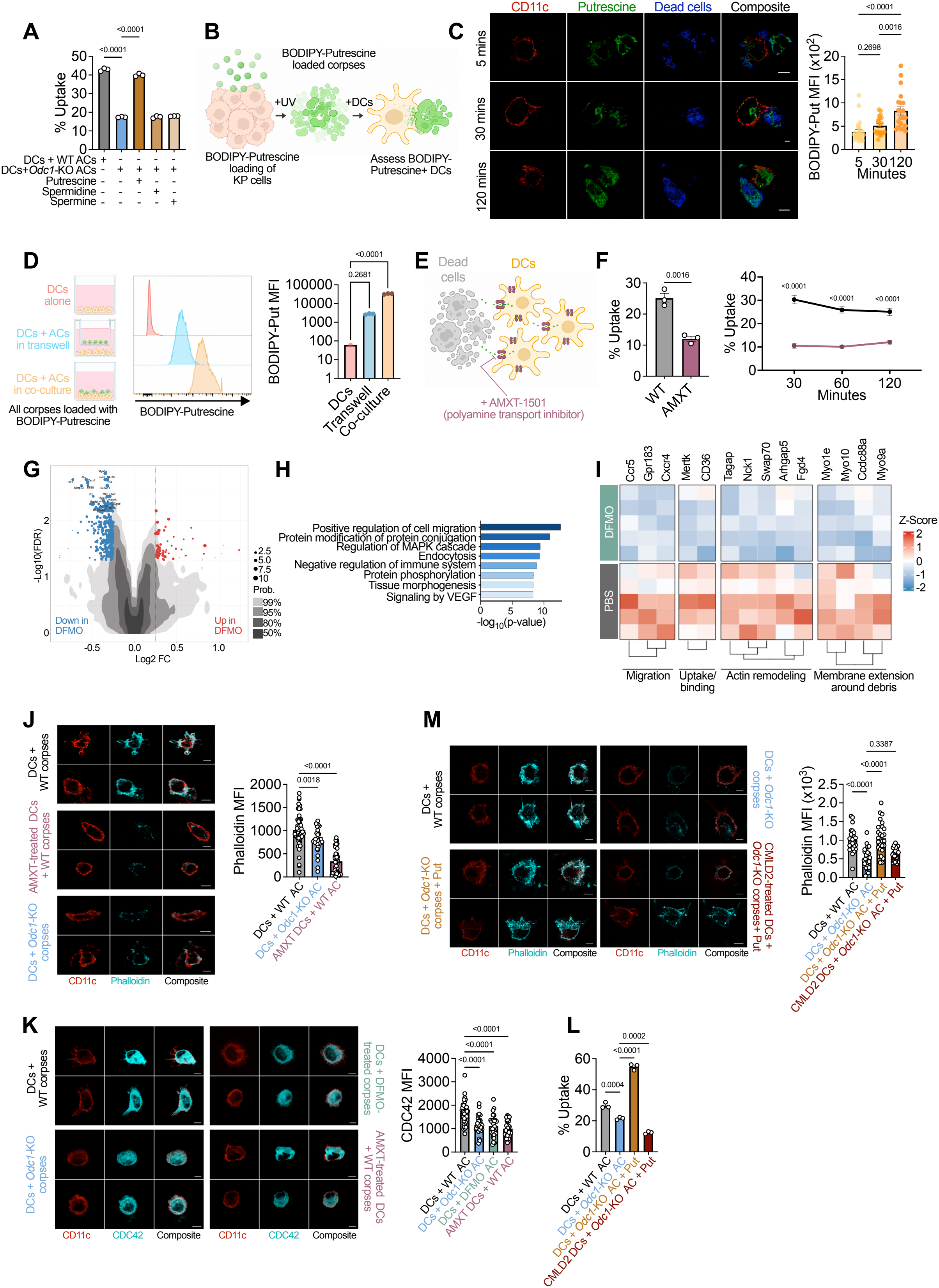
Dead cell-derived putrescine promotes DC efferocytosis through actin remodeling. **A)** Cell death was induced with UV-irradiation in WT and Odc1-KO KP cells. Corpses, either in the presence of vehicle or the indicated polyamine, were then co-cultured with DCs for 2 hours and engulfment measured by flow cytometry. **B)** Live KP cells were incubated for 16 hours with BODIPY-putrescine and UV irradiated to generate BODIPY-putrescine-labeled corpses prior to incubation with DCs. **C)** Representative IF imaging of BODIPY-putrescine-loaded corpses incubated with DCs for the indicated time period. Quantification indicates BODIPY-putrescine MFI within DCs. **D)** KP cells were loaded with BODIPY-Putrescine as in (B) and following UV irradiation incubated with DCs for 2h under the indicated culture conditions. BODIPY-putrescine MFI in DCs is quantified. Representative histograms are shown. **E)** Schematic of AMTX-1501-mediated inhibition of polyamine transport of DCs. **F)** DCs were pre-treated with 15μM of AMXT1501 for 16 hours, washed, and then cultured with KP corpses for 2h. Dead-cell uptake quantified at 2 h (left panel) and over time (right panel). **G)** Volcano plot depicting differentially expressed genes between DCs fed vehicle or DFMO-treated dead Jurkat cells **H)** Pathway analysis of downregulated DEGs in DCs fed DFMO-treated corpses relative to vehicle-treated. **I)** Curated heatmap showing expression of selected genes associated with the indicated cellular program in DCs fed vehicle-treated corpses relative to DCs exposed to DFMO-treated dead cells. **J)** Representative fluorescence images of F-actin stained with phalloidin and quantification of phalloidin MFI in DCs after 120 mins culture with WT or *Odc1*-KO corpses, or in AMXT-pre-treated DCs fed WT dead cells. **K)** Representative fluorescence images and quantification of CDC42 MFI in DCs after 120 mins culture with WT/vehicle, *Odc1*-KO, or DFMO-treated dead cells, or in AMXT-treated DCs fed vehicle-treated dead cells. **L,M)** DCs were treated with 30μM of CMLD-2 for 16 hours, and then co-cultured with WT or *Odc1*-KO corpses +/- pre-treatment with putrescine prior to cell death induction. **L)** Uptake and **M)** Phalloidin staining was quantified 120 mins post-co-culture. Unless stated otherwise, data are presented as mean ± SEM and representative of at least three independent experiments, Statistical significance was determined by one-way ANOVA in **A, C**, **D**, **J-M**; an unpaired two-tailed Student’s t-test in **F** (left); multiple unpaired two-tailed t-tests in **F** (right).

To investigate more broadly how corpse-derived putrescine primes DCs for efferocytosis, we examined the DC transcriptome after uptake. Control or DFMO-treated Jurkat cells were UV-irradiated and co-cultured with DCs followed by RNA-Seq of sorted DCs. The use of human cell corpses allowed for dead-cell-derived transcripts to be computationally separated from DC-intrinsic ones. DCs exposed to DFMO-treated dead cells showed significant transcriptional differences to control cells (**Fig. 3G**), with differentially expressed genes converging on several functional programs, including genes associated with migration and endocytosis (**Fig. 3H**), processes that, like efferocytosis, rely on the actin cytoskeleton^25^. Efferocytosis is ultimately executed by the phagocyte cytoskeleton, where engagement of apoptotic cell ligands converges on localized actin polymerization that drives phagocytic cup formation and corpse internalization^26^. Indeed, we found a number of genes involved in membrane extension, actin remodeling, and phagosome dynamics were reduced in DCs exposed to DFMO-treated corpses (**Fig. 3I**).

Building on these observations, we considered whether dead-cell-derived putrescine acts on the DC cytoskeleton to govern efferocytosis. We cultured DCs with *Odc1*-KO or control KP corpses, and, in parallel, exposed AMXT-1501-treated DCs to dead KP cells to block DC-mediated polyamine uptake. Cells were then stained with phalloidin, which binds filamentous actin (F-actin), and subject to immunofluorescence imaging. Relative to controls, phalloidin signal in DCs was significantly diminished 15 minutes after co-culture with *Odc1*-KO corpses and in AMXT-1501-treated DCs (**Fig. S2A**). At 2 hours, DCs engulfing control corpses assembled extensive F-actin structures, whereas AMXT-1501-treated DCs and DCs fed *Odc1*-KO cells did not **(Fig. 3J)**. In support of altered actin dynamics, our transcriptomic data also showed reduced *Myo1e* expression in *Odc1*-KO-fed DCs (**Fig. 2I**). MYO1E is a class I myosin recruited to phagocytic cups, where it links the plasma membrane to the underlying actin network and contributes to efficient phagocytic cup progression and closure^27^. In agreement with our RNA-Seq data, immunofluorescent imaging showed reduced MYO1E abundance in DCs exposed to DFMO-treated or *Odc1*-KO corpses, and in DCs pre-treated with AMXT-1501, relative to their respective controls (**Fig. S2B**). These data suggest that dead-cell-derived putrescine governs DC efferocytosis through regulation of the actin cytoskeleton.

Actin remodeling during engulfment is coordinated by Rho-family GTPases, including Rac1 and Cdc42. Rac1 promotes actin polymerization and phagocytic cup formation during corpse engulfment^28,29^, while Cdc42 controls actin organization and supports antigen capture in DCs^30,31^. We therefore asked whether reduced corpse polyamine availability alters these regulators. We assessed Rac1 activation in DCs expressing a FRET-based biosensor, in which Rac1 activation produces a confirmational change and increase in FRET signal. This approach enables dynamic monitoring of Rac1 activity during dead-cell uptake. We noted significantly reduced Rac1 activity in DCs fed *Odc1*-KO corpses than in controls **(Fig. S2C**). IF imaging also revealed reduced Cdc42 abundance in DCs exposed to DFMO-treated or *Odc1*-KO corpses, and in DCs with blocked polyamine uptake (**Fig. 3K**), suggesting that loss of dead-cell-derived putrescine impairs key upstream regulators of actin remodeling.

Previous work in macrophages has shown that dead cell-derived arginine, converted intracellularly to putrescine after engulfment, is dispensable for the first round of corpse uptake but required for continual efferocytosis of subsequent targets. In that setting, putrescine promotes Rac1-mediated engulfment by enhancing HuR-mediated stabilization of Mcf2 mRNA, increasing expression of the Rac1-activating GEF Dbl (encoded by *Mcf2*)^32^. In this context, we find DCs differ to macrophages in two important respects: firstly, DCs performed little serial efferocytosis in vitro (**Fig. S2D**) and secondly, DCs require *exogenously* acquired putrescine for the first round of engulfment, arguing for a mechanism distinct from that in macrophages^32^. Indeed, unlike DCs, murine macrophages could engulf DFMO-treated (**Fig. S2E**) or *Odc1*-KO (**Fig. S2E**) corpses as efficiently as control dead cells. Cord-blood derived human macrophages also exhibited no defect in engulfing polyamine-depleted corpses (**Fig. S2E**).

Despite these distinctions between macrophages and DCs, we probed whether HuR might act downstream of putrescine in DCs, especially given recent reports revealing that both *Cdc42* and *Myo1e* transcripts bind HuR^33,34^. We reasoned that if this was true, disrupting HuR mRNA binding should abolish the ability of exogenous putrescine to rescue DC engulfment of *Odc1*-KO corpses (as seen in **Fig. 2A**). Indeed, while exogenous putrescine restored uptake of *Odc1*-KO dead cells, this rescue was lost in DCs pre-treated with CMLD-2, an inhibitor of HuR mRNA binding^32^ (**Fig. 3L**). To test whether this reflected regulation of the cytoskeleton, we imaged F-actin in DCs exposed to control or *Odc1*-KO corpses in the presence or absence of putrescine and CMLD-2. DCs fed *Odc1*-KO dead cells again showed reduced phalloidin signal, which was restored by putrescine, but not in the presence of CMLD-2 (**Fig. 3M**). Likewise, putrescine supplementation restored MYO1E abundance in DCs exposed to *Odc1*-KO corpses, which was lost with CMLD-2 treatment (**Fig. S2G**).

Here, we show that putrescine released from dying cells is required for efficient efferocytosis by DCs via HuR-dependent cytoskeleton remodeling. Several previous reports have established that the dead cell metabolome instructs phagocyte biology after engulfment ^35–38^. Apoptotic cells are also active regulators of their environment. Elliott et al. identified ATP and UTP as caspase-dependent ‘find-me’ signals, and Medina et al. showed that apoptosis generates a selective, PANX1-regulated metabolite secretome that alters gene programs in surrounding cells^17,39^. In those studies, metabolites primarily communicated the presence of dying cells to neighboring cells or recruited phagocytes. Our findings add new detail to this picture, where dead-cell derived metabolites not only act as messengers that attract and prime nearby phagocytes^40^, or as modulators of phagocyte biology post-ingestion^5^, but as executors of engulfment prior to ingestion. In this sense, dying cells produce metabolites that actively regulate their own internalization. Our observations also imply that corpse recognition and engulfment can be metabolically uncoupled - a corpse may remain visible to a DC yet fail to trigger or sustain the cytoskeletal response that engulfment requires.

Our data are consistent with Medina *et al.* in showing that spermidine is released from apoptotic cells.^40^. Interestingly, that work did not capture putrescine in the supernatant, and our own profiling of the dead cell secretome failed to observe elevated putrescine compared to live cells, although we did find putrescine significantly elevated in dead cell pellets, as was found in the Medina *et al.* study. It is possible that the cell type of origin dictates the metabolites released during cell death, with some metabolites conserved across cell types, and others being cell-specific. Nonetheless, only putrescine, and not spermidine or spermine, rescued engulfment of polyamine-deficient corpses, and we observed transfer of putrescine from dying cells to DCs both during direct culture and when physically separated. Furthermore, we could visualize this metabolic transfer between corpse and DC prior to engulfment. However, BODIPY-labelled putrescine may differ from the endogenous metabolite in its release and uptake. Putrescine may also act locally, being released and/or imported only during early tethering, which would be consistent with the greater transfer we measured in direct co-culture. Close apposition could concentrate the metabolite, limit its diffusion, or permit an additional contact dependent route. Such a mechanism would accord with the emerging importance of transport programs in efferocytosis^41^. Previous work showed that efferocytosis stimulates actin, PI3K and Rac1-dependent polyamine import in macrophages, where imported spermidine and spermine accumulate after corpse uptake and contribute to anti-inflammatory reprogramming^42^. In our system, transport inhibition compromised uptake itself, placing the importance of polyamine acquisition earlier in the engulfment sequence for DCs.

Yurdagul et al. showed that macrophages metabolize arginine and ornithine recovered from an engulfed apoptotic cell through ARG1 and ODC1. The resulting putrescine enhances HuR-dependent stabilization of Mcf2 mRNA, increases expression of the Rac guanine-nucleotide exchange factor (GEF) Dbl, and enables uptake of subsequent corpses^32^. How HuR supports DC efferocytosis is not yet clearly defined. In human cells, Dbl also catalyzes nucleotide exchange on Cdc42^43,44^ and the efferocytic regulator RhoA^43^, and in murine intestinal epithelium Cdc42 mRNA is a direct HuR target^34^. Consistent with this, DCs exposed to polyamine-deficient corpses showed reduced Rac1 activity and Cdc42 abundance, raising the possibility that acquired putrescine promotes actin remodeling and corpse engulfment through HuR-dependent effects on one or both of these actin regulators.

In line with the work of Yurdagul *et al*., we find that dying cell polyamine synthesis is not required for engulfment by macrophages, but is selectively necessary for dendritic cell efferocytosis. Therefore, for DCs, cargo-associated putrescine appears to act before or during the first engulfment event, rather than being generated after internalization to prepare the phagocyte for the second target. These mechanisms need not be mutually exclusive, particularly as DCs engage in minimal serial efferocytosis, which limits the need for a pathway to support continual engulfment. Together, they indicate that dead cell metabolites regulate several phases of the efferocytic cycle, with their function determined by when they become available and by the specialization of the responding phagocyte. Conceptually, polyamine dependency may therefore reflect the division of labor among phagocytes, where macrophages require sustained clearance capacity, whereas DCs must couple selective acquisition of cellular material to antigen transport and presentation.

## Methods

### Mice

C57BL/6J (JAX, #000664) mice were used in this study. Mice were housed under specific-pathogen-free conditions in individually ventilated cages maintained at 21-22 °C and 39-50% humidity at the Icahn School of Medicine at Mount Sinai. Animals were acclimated for at least 1 week before experimental use and were age and sex matched within individual experiments. Mice were 7-14 weeks old. All animal procedures were approved by the Institutional Animal Care and Use Committee (IACUC) of the Icahn School of Medicine at Mount Sinai and were performed in accordance with institutional guidelines.

### Flow cytometry

Cells were stained in flow cytometry buffer (PBS, 2% bovine serum albumin, 5 mM EDTA) with the following anti-mouse monoclonal antibodies or staining solutions: anti-CD11c BV650 (Biolegend), anti-CD45 BUV805 (BD Horizon), anti-Calreticulin (Thermo Scientific; MA5-32131), anti-CD40 AF647 (Biolegend), anti-Annexin V APC (Biolegend), anti-CD47 APC (Biolegend), anti-CD24 PE-Cy7 (Biolegend), anti-PD-L2 PerCP-eFluor 710 (Thermo Scientific), anti-PD-L1 BV785 (Biolegend),anti-F4/80 PE-Cy7 (BioLegend), anti-B220 APC (BioLegend), anti-IA/IE Alexa Fluor 700 (Invitrogen), anti-CD86 eFluor 450 (BioLegend), anti-CD40 APC (Invitrogen), anti-CCR7 PE-Cy7 (BioLegend), 7-AAD (Biolegend), Live Dead Fixable Blue (ThermoFisher), Live Dead Fixable Green (ThermoFisher).

After staining, samples were acquired on a BD LSRFortessa or BD FACSymphony A5 using FACSDiva software v.7 (BD Biosciences) and analyzed using FlowJo.

### Dendritic cell purification and bone marrow-derived dendritic cell culture

Splenic DCs and bone marrow-derived dendritic cells (BMDCs) were generated as previously described^45^. Briefly, spleens were mechanically dissociated and enzymatically digested in PBS containing Liberase (500 µg ml⁻¹; Roche Diagnostics) and recombinant DNase I (50 ng ml⁻¹; Roche Diagnostics). Following digestion, splenocytes were filtered and subjected to pre-enrichment using a very-low-density OptiPrep gradient.

For DC enrichment, splenocytes were resuspended in 4.2 ml RPMI medium supplemented with 5 mM EDTA and 5% FBS, and mixed with 1 ml OptiPrep (Sigma). The cell suspension was layered between a bottom phase consisting of 3 ml PBS supplemented with 5 mM EDTA, 5% FBS and 1 ml OptiPrep, and a top phase consisting of 1.8 ml PBS containing 5 mM EDTA and 5% FBS. Gradients were centrifuged at 500 ×g for 20 min at room temperature without brake. The low-density fraction at the interface between the top and middle layers was collected and used for downstream DC isolation.

For generation of BMDCs, bone marrow cells were isolated from mouse long bones and cultured in IMDM supplemented with 10% FBS, 20 mM L-glutamine, 100 U ml⁻¹ penicillin-streptomycin, 50 µM 2-mercaptoethanol and granulocyte-macrophage colony-stimulating factor (GM-CSF; 50 ng ml⁻¹), derived from supernatant of GM-CSF expressing J558 cells. Cells were cultured for 9-11 days according to established protocols. Immature BMDCs were harvested by gentle collection of semi-adherent cells and used for subsequent experiments.

### Bulk RNA sequencing

Per replicate, 12-15K BMDCs were sorted on BD FACS Symphony S6 sorter (BD Biosciences) into RNA lysis buffer in 1.5ml tubes. Sorted cells were then shipped to Azenta Life Science (South Plainfield, NJ) for subsequent ultra-low input RNA-sequencing. Their protocol for RNA extraction, library preparation and sequencing are as follows:

Total RNA was extracted using Qiagen RNeasy Plus Mini kit following manufacturer’s instructions (Qiagen, Hilden, Germany). Extracted RNA samples were quantified using Qubit 2.0 Fluorometer (Life Technologies, Carlsbad, CA, USA) and RNA integrity was checked using Agilent TapeStation 4200 (Agilent Technologies, Palo Alto, CA, USA).

Ultra-low input RNA sequencing library was prepared by using SMART-Seq HT kit for full-length cDNA synthesis and amplification (Takara Bio, San Jose, CA, USA), and Illumina Nextera XT (Illumina, San Diego, CA, USA) library was used for sequencing library preparation. Briefly, cDNA was fragmented, and adaptor was added using Transposase, followed by limited-cycle PCR to enrich and add index to the cDNA fragments. The sequencing library was validated on the Agilent TapeStation (Agilent Technologies, Palo Alto, CA, USA), and quantified by using Qubit 2.0 Fluorometer (Thermo Fisher Scientific, Waltham, MA, USA) as well as by quantitative PCR (KAPA Biosystems, Wilmington, MA, USA).

The sequencing libraries were multiplexed and clustered onto a flow cell. After clustering, the flow cell was loaded onto the Illumina HiSeq instrument according to manufacturer’s instructions. The samples were sequenced using a 2x150bp Paired End (PE) configuration. Image analysis and base calling were conducted by the HiSeq Control Software (HCS). Raw sequence data (.bcl files) generated from Illumina HiSeq was converted into fastq files and de-multiplexed using Illumina bcl2fastq 2.20 software. One mismatch was allowed for index sequence identification. After investigating the quality of the raw data, sequence reads were trimmed to remove possible adapter sequences and nucleotides with poor quality using Trimmomatic v.0.36. The trimmed reads were mapped to the Mus musculus reference genome (mm10) available on ENSEMBL using the STAR aligner v.2.5.2b. Unique raw gene counts table were calculated by using FeatureCounts from the Subread package v.1.5.2. Only unique reads that fell within exon regions were counted. After extraction of gene counts, the gene counts table was used for downstream differential expression analysis. Gene expression was computed as normalized transcript counts per million for individual samples to control for transcript sequencing variability across runs.

### *In vitro* phagocytosis assay

To induce apoptosis, parental, GFP-expressing or mCherry-expressing KP cells were irradiated with ultraviolet light for 45 min and incubated overnight at 37 °C with 5% CO₂. Where indicated, KP cells were labeled with CellTrace Violet (1:800; Invitrogen, C34557), LIVE/DEAD Near-IR (1:500; Invitrogen, L10119) for 30 min at 37 °C before incubation with DCs. Where indicated, KP cells were treated for 6-8 h before UV irradiation with DFMO (2 mM; Enzo Life Sciences, ALX-270-283), Brequinar (10 µM; MedChemExpress, HY-108325), Tetrahydrouridine (100 µM; MedChemExpress, HY-15345A), Mycophenolic acid (10 µM; MedChemExpress, HY-B0421), CRCD2 (50 µM; Selleck Chemicals, E1406), Allopurinol (100 µM; MedChemExpress, HY-B0219), AG-270 (10 µM; MedChemExpress, HY-138630), CBR-5884 (50 µM; MedChemExpress, HY-100012), SHIN2 (0.5 µM; a gift from the Joshua Lab), nor-NOHA (500 µM; Cayman, 10006861), BSO (500 µM; MedChemExpress, HY-106376A), putrescine (1 mM; MP Biomedicals, 0210044105), spermidine (350 µM) or spermine (100 µM). DCs were pre-treated, where indicated, with AMXT-1501 (15 µM; MedChemExpress, HY-124617) or CMLD-2 (30 µM; EMD Millipore 5.38339), for 16 hours or an equivalent volume of H2O or DMSO as a vehicle control. Unless otherwise stated, DCs were incubated with dead cells at a 1:3 DC to dead-cell ratio for 2 h. Phagocytosis was assessed by flow cytometry.

#### HMGB1 ELISA

High mobility group box protein-1 (HMGB1) levels were measured in the supernatant of WT or Odc1-KO KP cells 16 hours post UV-irradiation using the mouse HMGB1 enzyme-linked immunosorbent assay (ELIZA) kit (Invitrogen, #EEL102) according to the manufacturer’s instructions.

#### Total Polyamine Assay

Total polyamine levels were measured in WT or Odc1-KO KP cells 16 h after UV irradiation. Cells were trypsinized and washed, and the resulting cell pellets were analyzed using the Total Polyamine Assay Kit (Abcam, ab239728) according to the manufacturer’s instructions.

### *In vivo* phagocytosis assay

WT or Odc1-KO KP cells, or vehicle or DFMO-treated Jurkat cells, were UV-irradiated as described above. Cells were collected and labeled with CellTrace Violet (1:500) for 30 min at 37 °C. Following labeling, 1 × 10⁶ KP cells or 1 × 10⁷ Jurkat cells were injected intravenously into each mouse. Mice were euthanized 2 h after injection, and spleens were processed for DC enrichment. As described previously^45^, spleens were digested in PBS containing Liberase (500 µg mL⁻¹; Roche Diagnostics) and recombinant DNase I (50 ng mL⁻¹; Roche Diagnostics). DCs were pre-enriched from splenocytes using the very-low-density gradient described above. The low-density fraction was collected from the interface between the top and middle layers and analyzed by flow cytometry.

### Confocal immunofluorescence microscopy

BMDCs were plated on glass coverslips and fixed for 15 min on ice in 3.7% (wt/vol) paraformaldehyde. Cells were quenched for 10 min with 50 mM NH₄Cl in PBS, permeabilized with 0.1% Triton X-100 in PBS for 30 min at room temperature, and subsequently blocked in PBS containing 1% BSA for 30 min.

Cells were incubated with primary antibodies diluted in blocking buffer for 1 h at room temperature, washed twice with PBS, and incubated for 1 h with fluorophore-conjugated secondary antibodies. After washing, coverslips were mounted onto glass slides using ProLong Gold Antifade Reagent (Thermo Fisher Scientific).

Images were acquired using a Zeiss LSM 780 confocal microscope (Carl Zeiss) equipped with ×20 or ×63 objectives. Z-stack image series were collected using identical acquisition settings across conditions. Image processing and analysis were performed using Zeiss LSM Image Browser and Fiji software.

### NIH-3T3 cell lines expressing inducible cell-death constructs

NIH-3T3 fibroblasts expressing activatable Caspase-8 chimeric proteins were generated as previously described^21^. Cells were maintained in DMEM supplemented with 10% FBS, 2 mM L-glutamine, 100 U ml⁻¹ penicillin and 100 µg ml⁻¹ streptomycin at 37 °C in 5% CO₂.

Dimerization of FV-tagged fusion proteins was induced by overnight treatment with the chemical homodimerizer AP20187 (500 nM; Clontech), thereby triggering caspase-8-dependent cell death. NIH-3T3 cells expressing the death-inducing constructs were subsequently used as targets in DC feeding assays. BMDCs were co-cultured with NIH-3T3 target cells for 2 h at a ratio of one DC to two target cells.

### FRET imaging of Rac1 activation in DCs

The plasmid encoding the dominant-negative Y40C Rac1 FRET sensor pCAGGS-RaichuEV-Rac1 (Y40C; Addgene, #164903) was obtained from Addgene. The wild-type version of the Rac1 FRET sensor was generated by PCR-based site-directed mutagenesis followed by Gibson assembly (NEB, E2621). On day 7 of differentiation, 6 × 10⁶ BMDCs were transfected with 5 µg of each plasmid using Lipofectamine (Invitrogen, #18324012). Cells were collected 48 h after transfection and used for FRET microscopy. Cells were imaged in phenol red-free IMDM containing 10% FBS in a heated, closed chamber.

Images were acquired on a widefield Leica DMi8 microscope (Leica Microsystems, Wetzlar, Germany) operated using LAS X software v.3.7.6.25997 at the Microscopy and Advanced Bioimaging CoRE of the Icahn School of Medicine at Mount Sinai. An HC Plan Apo 63×/1.4 objective (part no. 506349; Leica Microsystems) was used. Excitation was provided by a SpectraX LED light source (Lumencor, Oregon, USA) at 440 nm and 2.0% power for CFP-CFP and FRET signals, 510 nm and 26% power for YFP-YFP signals, 550 nm and 8% power for DCs, and 640 nm and 8% power for apoptotic cells. A brightfield channel was acquired to verify focus. The following filter sets were used: C/Y FRET (part no. 525350; Leica Microsystems), mounted on Leica fast excitation and emission filter wheels with 50-ms switching times; DsRed (part no. 525310; Leica Microsystems); and the SpectraX Quad Cube in the far-red band (excitation, 640 nm; beam splitter, 660 nm; emission, 720/100 nm). Images were acquired using a Leica DFC-9000GT monochrome sCMOS camera at 16-bit depth, with the gain set to “low noise and high well capacity” and 3 × 3 binning. Exposure times were 75 ms for FRET, 35 ms for CFP-CFP, 35 ms for YFP-YFP, 3 ms for DCs, 10 ms for CellTrace Far Red and 10 ms for brightfield. Time-lapse imaging comprised 20 frames per field acquired at the minimum possible interval, corresponding to approximately 10 min of total imaging. A 3-µm z-stack was acquired for each of 4-8 fields per condition. Z-stacks were processed in LAS X using maximum-intensity projection. Following background subtraction, Rac1 activation was quantified as the YFP/CFP fluorescence-intensity ratio. Ratio images were generated and analyzed in Fiji. Multiple cells were analyzed per condition using identical acquisition parameters.

### *In vivo* DC migration assay

For DC migration assays, 4 × 10⁶ UV-irradiated mCherry⁺ WT or Odc1-KO KP cells in a volume of 20 µL were injected per foot. Mice were euthanized 72 h after injection, and popliteal lymph nodes were collected and digested with collagenase IV (0.25 mg/mL; Sigma, C5138-1G) for 20 min at 37 °C with agitation at 80 rpm Samples were passed through a 70 µm cell strainer and analyzed by flow cytometry.

### Transwell assay

Using 24mm Transwell inserts with 0.4-µm polycarbonate membranes (Costar, #3412), 2 × 10⁶ KP cells were seeded in each insert and cultured overnight. Cells were treated with 2 µM BioTracker Putrescine Polyamine Green Fluorescent Live Cell Probe (MilliporeSigma, SCT248) 4-6 h before UV irradiation. After overnight incubation following irradiation, the Transwell inserts were transferred to 6-well plates containing 1 × 10⁶ BMDCs per well and co-incubated for 2 h. Green polyamine fluorescence in DCs was measured by confocal microscopy or flow cytometry.

### Generation of Odc1-KO cell lines

Three guide sequences targeting Odc1 (listed in Appendix II) were cloned into the LentiCRISPR v2 transfer plasmid encoding Cas9 and a puromycin-resistance cassette (a gift from Dr. Brian Brown). To generate Odc1-targeting lentiviral vectors, equimolar amounts of the individual plasmids were pooled and transfected into HEK293T cells as described above. Following concentration of the viral supernatants as described above, KP cells were transduced with the lentiviral vectors. Two days after transduction, cells were exposed to increasing concentrations of puromycin in putrescine-supplemented complete RPMI medium. The appropriate puromycin concentration was defined as the minimum concentration that eliminated all non-transduced cells while maintaining the viability of transduced cells. Selected cells were subsequently weaned from puromycin and allowed to proliferate for 2-3 days. Cells were then single cell sorted into 96-well plates using a BD FACSAria sorter. Individual clones were expanded until at least 1 × 10⁶ cells could be collected for validation of Odc1 loss by western blotting, as described below. In addition, total polyamine content was measured in frozen pellets containing 1 × 10⁶ WT or Odc1-KO cells using the Total Polyamine Assay Kit (Abcam, ab239728) according to the manufacturer’s instructions.

To generate mCherry WT and Odc1-KO cell lines, lentiviral vectors carrying the pHR OVA/p2a/mCherry-Caax plasmid (Addgene, #113030) were produced as described above. WT and Odc1-KO cells were transduced and subsequently sorted on the basis of mCherry expression using a BD FACSymphony A6 sorter.

### Western blotting

Western blotting was performed as previously described. Briefly, cells were washed with ice-cold PBS and lysed in 1× Cell Signaling lysis buffer (20 mM Tris-HCl [pH 7.5], 150 mM NaCl, 1 mM Na₂EDTA, 1 mM EGTA, 1% Triton X-100, 2.5 mM sodium pyrophosphate, 1 mM β-glycerophosphate, 1 mM Na₃VO₄, and 1 μg/mL leupeptin; Cell Signaling Technologies), supplemented with 1 mM PMSF. Lysates were subjected to three freeze-thaw cycles, followed by centrifugation at 20,000 × g for 10 min at 4°C. The supernatant was collected, mixed with LDS loading buffer, heated at 70°C for 10 min, and resolved on precast 4-12% bis-tris protein gels (Life Technologies). Proteins were transferred onto nitrocellulose membranes using the iBLOT 2 system (Life Technologies) in accordance with the manufacturer’s instructions. Membranes were blocked with 5% (w/v) non-fat dry milk and 0.1% Tween-20 in TBS, then incubated overnight at 4°C with primary antibodies diluted in TBS containing 5% (w/v) BSA and 0.1% Tween-20. Primary antibodies used were anti-Odc1 (1:1000; Abcam, #ab97395) and anti-α-tubulin (1:5000; Sigma, #DM1A). After washing, membranes were incubated with HRP-conjugated secondary antibodies (Pierce) in 5% milk and 0.1% Tween-20 in TBS, and developed using SuperSignal West Pico or SuperSignal Femto chemiluminescent substrates (Pierce). Blots were imaged on ImageQuant 800 Western blot imaging system (Cytiva).

#### Metabolomics

##### Sample Prepration and Metabolite extraction

KP cells were seeded into each 6-well plate 1 x 10^6^ cells per well and incubated overnight. Next day the KP cells were UV-irradiated and incubated for 16 hours. Post-incubation, media was collected and spun down to remove any remaining debris. Cells on the plate were washed 2x with cold saline and was snap-frozen and collected in cold 80% methanol. Cell pellet samples then were spun down and the supernatant were collected. Samples were stored at −80 °C and thawed on ice. Metabolites were extracted from 100 µL of medium with 400 µL of methanol containing 1 µM ¹³C,¹⁵N-labelled amino acid mix (MSK-A2-1.2, Cambridge Isotope Laboratories) as internal standards. Samples were vortexed, incubated on dry ice for 30 min to precipitate protein and centrifuged at 20,000g for 20 min at 4 °C. Supernatant (400 µL) was dried in a vacuum evaporator (Genevac EZ-2 Plus) and reconstituted in 100 µL of water (Milli-Q, 18.2 MΩ·cm). Reconstituted extracts were incubated on ice for 20 min with intermittent vortexing and clarified by centrifugation at 20,000g for 20 min at 4 °C. A pooled quality control (QC) sample was prepared by combining an aliquot (∼20 µL) of each extract.

##### Targeted polar metabolite profiling by LC-MS/MS

Polar metabolites were measured with a targeted method covering 265 metabolites (530 MRM transitions; **Supplementary Table 1**) by ion-pairing reversed-phase liquid chromatography on a 1290 Infinity II UHPLC coupled to a 6495D triple quadrupole mass spectrometer (Agilent Technologies) with electrospray ionization in negative mode. Separation used a ZORBAX RRHD Extend-C18 column (2.1 × 150 mm, 1.8 µm; 759700-902, Agilent) at 35 °C and 0.25 mL min⁻¹. Mobile phase A was water with 3% methanol (A456, Fisher Scientific) and mobile phase B was methanol. Both contained 10 mM tributylamine (90780, Sigma-Aldrich), 15 mM acetic acid (A113, Fisher Scientific) and 5 µM medronic acid (5191-4506, Agilent). The gradient was 0% B for 0-2.5 min, 0-20% B over 2.5-7.5 min, 20-45% B over 7.5-13 min, 45-99% B over 13-20 min and 99% B for 20-24 min. The injection volume was 5 µL. The column was then backflushed with acetonitrile (0.25 mL min⁻¹ for 24.05-27 min, 0.8 mL min⁻¹ for 27.5-31.35 min and 0.6 mL min⁻¹ for 31.35-31.50 min) and re-equilibrated in 100% A (0.4 mL min⁻¹, 32.25-40 min). Source settings were gas temperature 150 °C, gas flow 13.0 L min⁻¹, nebulizer 45 psi, sheath gas temperature 325 °C, sheath gas flow 12.0 L min⁻¹, capillary voltage 2,000 V, nozzle voltage 500 V and fragmentor 166 V. Metabolites were acquired by dynamic multiple reaction monitoring with two transitions per compound (**Supplementary Table 1**). Identities were confirmed by retention time and transitions of authentic chemical standards. Peak areas were integrated in Skyline-daily v26.1.1.309.

Samples were analyzed in randomized order with the pooled QC injected 6 times across the run, together with a method blank and a carryover (double) blank. Stable isotope-labelled internal standards were monitored in every injection to detect outliers (>3 s.d. from the mean) and signal drift. Metabolites were retained if the pooled-QC coefficient of variation (CV) was ≤30%, carryover was ≤20% and blank background was ≤50% of sample signal. In total, 143 metabolites were detected in media and passed these criteria, and these are reported. The median pooled-QC CV was 2.3% (interquartile range 1.5-3.9%, n = 6).

##### Targeted metabolomics with the AbsoluteIDQ p180 kit

Cells and media were analysed with the AbsoluteIDQ p180 kit (Biocrates Life Sciences), which quantifies up to 188 metabolites across amino acids, biogenic amines, acylcarnitines, glycerophospholipids, sphingomyelins and hexoses, according to the manufacturer’s instructions on a 1290 Infinity II UHPLC coupled to a 6495D triple quadrupole mass spectrometer (Agilent). Cells were lysed in 25 µL of isopropanol with three cycles of sonication and freezing at −80 °C, and 10 µL of the supernatant was analysed. Media (100 µL) were dried under nitrogen and reconstituted in 20 µL of water (fivefold concentration), and reported concentrations were corrected for this factor. Amino acids and biogenic amines were derivatized with phenyl isothiocyanate on the kit plate and quantified by LC–MS/MS against a seven-point calibration with stable isotope-labelled internal standards. Acylcarnitines, glycerophospholipids, sphingomyelins and hexoses were measured by flow injection analysis (FIA)–MS/MS and quantified against internal standards. Concentrations were calculated in WebIDQ (Biocrates) v5. Kit QCs at three levels, a pooled study QC (n = 3) and PBS blanks (n = 3) were run on the same plate. Metabolites with pooled-QC CV >35% or blank background >50% were excluded, leaving 115 metabolites in cells and 109 in media. Media concentrations are reported per volume of medium (µM) and cell concentrations were normalized to cell number.

##### Metabolomic pathway analysis

Metabolites present at significantly higher levels in supernatants from UV-irradiated KP cells than in supernatants from live KP cells, as identified by the targeted metabolomic analyses described above, were subjected to pathway analysis using the Pathway Analysis module of MetaboAnalyst.^46^ Metabolite names were matched to KEGG and HMDB identifiers using the built-in compound name-mapping tool. Pathway enrichment was assessed by over-representation analysis using the hypergeometric test, and pathway impact was calculated by topology analysis based on relative-betweenness centrality, with the Mus musculus KEGG pathway library as the reference.

## Acknowledgements

We would like to thank Dr. Andrew Oberst for kindly gifting the NIH-3T3-CASP8 cell line utilized in these studies.

---

**Supplemental Figure 1**. **A)** Overview of inhibitors used to target indicated pathway and enzyme. **B)** Schematic of the generation of *Odc1*-KO KP cells using CRISPR-Cas9. **C)** Western blot analysis of ODC1 abundance in KP cells transduced with Cas9 + sgCTRL or sgOdc1. **D)** Total polyamine levels in WT and *Odc1*-KO KP cells measured using a colorimetric assay. Bars represent mean ± SD. **E)** Surface expression of MHC-II, CCR7, CD86, CD40, PD-L1 and PD-L2 in DCs 2 h after uptake of WT or DFMO treated dead cells, measured by flow cytometry and shown as MFI. **F)** Relative abundance of ADP released into the supernatant by WT and Odc1-KO dead cells 16 hours post UV-irradiation. **(G)** Volcano plots showing differentially abundant metabolites in cell pellets from live and UV-irradiated Kras^G12D/+^ Tp53^−/−^ (KP) tumor cells. Data are Statistical significance was determined by an unpaired two-tailed Student’s t-test in **D**,**F.**

**Supplemental Figure 2. A)** Representative fluorescence images of F-actin stained with phalloidin and quantification of phalloidin MFI in DCs after 15 mins culture with WT or Odc1-KO corpses, or in AMXT-pre-treated DCs fed WT dead cells. **B)** Representative fluorescence images and quantification of MYO1E fluorescence intensity in DCs 120 mins post incubation with WT, Odc1-KO, or DFMO-treated dead cells, or in AMXT-treated DCs fed WT dead cells. **C)** RAC1 activity in DCs fed WT or Odc1-KO dead cells, measured over time using a FRET-based RAC1 activity biosensor. **D)** Capacity for serial phagocytosis by BMDCs or BMDMs was assessed by incubating the phagocytes in 1:1 ratio of either CTV- or NIR-labelled UV-irradiated KP cells. CTV+NIR+ double positive BMDCs or BMDMs was quantified by flow cytometry. **E)** Murine BMDMs were fed for 120 mins with WT or DFMO-treated, CTV-labelled corpses. CTV+ BMDMs were then quantified via flow cytometry. **F)** Murine BMDMs (Left) or human cord-blood-derived macrophages (right) were fed for 120 mins with WT or Odc1-KO, CTV-labelled corpses. CTV+ cells were then quantified via flow cytometry. **G)** DCs were treated with 30μM of CMLD-2 for 16 hours, extensively washed, and then co-cultured with WT or Odc1-KO corpses +/- pre-treatment with putrescine prior to cell death induction. MYO1E staining were quantified 120 mins post-co-culture. Data are presented as mean ± SEM of at least three independent experiments. Statistical significance was determined by Statistical significance was determined by one-way ANOVA in **A, B** and **G**; an unpaired two-tailed Student’s t-test in **D.**

