## Supplemental Figure 1 for "Dead Cell-derived Putrescine Instructs Dendritic Cell Efferocytosis"

**A**

| Pathway | Inhibitor name | Target |
| --- | --- | --- |
| (1) De novo pyrimidine synthesis | Brequinar | DHODH |
| (2) Pyrimidine salvage/catabolism | Tetrahydrouridine | Cytidine deaminase |
| (3) De novo purine synthesis | Mycophenolic acid | IMPDH |
| (4) Purine catabolism | CRCD2 | Cytosolic 5’ nucleotidase II |
| (5) Purine catabolism | Allopurinol | Xanthine oxidase |
| (6) Polyamine synthesis | DFMO | Ornithine decarboxylase 1 |
| (7) Ornithine/urea synthesis | L-NOHA | Arginase I / Arginase II |
| (8) SAM synthesis/methion. cycle | AG-270 | MAT2A |
| (9) De novo serine synthesis | CBR-5884 | PHGDH |
| (10) One carbon metabolism | SHIN2 | SHMT1/SHMT2 |
| (11) Glutathione synthesis | Buthionine sulfoximine | Glutamate-cysteine ligase |

**B**

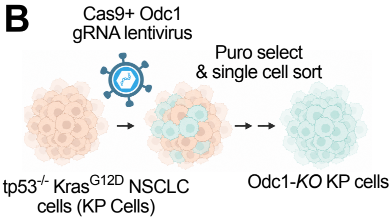


**C**

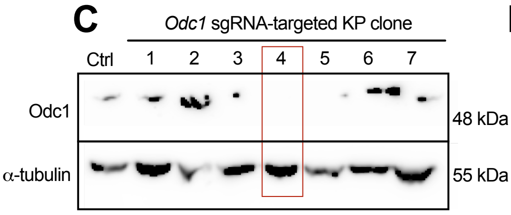


**D**

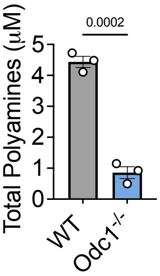


**E**

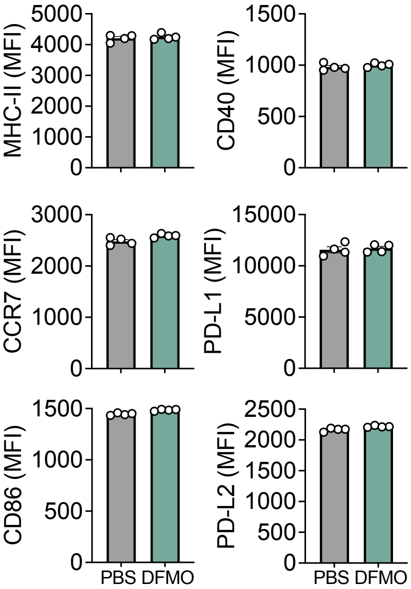


**F**

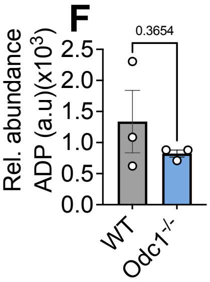


**G**

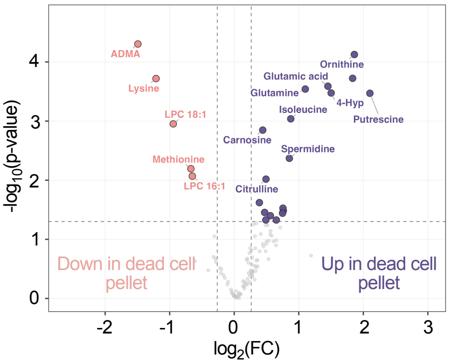
