## Supplementary figures and images for "Dead Cell-derived Putrescine Instructs Dendritic Cell Efferocytosis"

### Supplemental Figure 2

#### SUPPLEMENTAL FIGURE 2

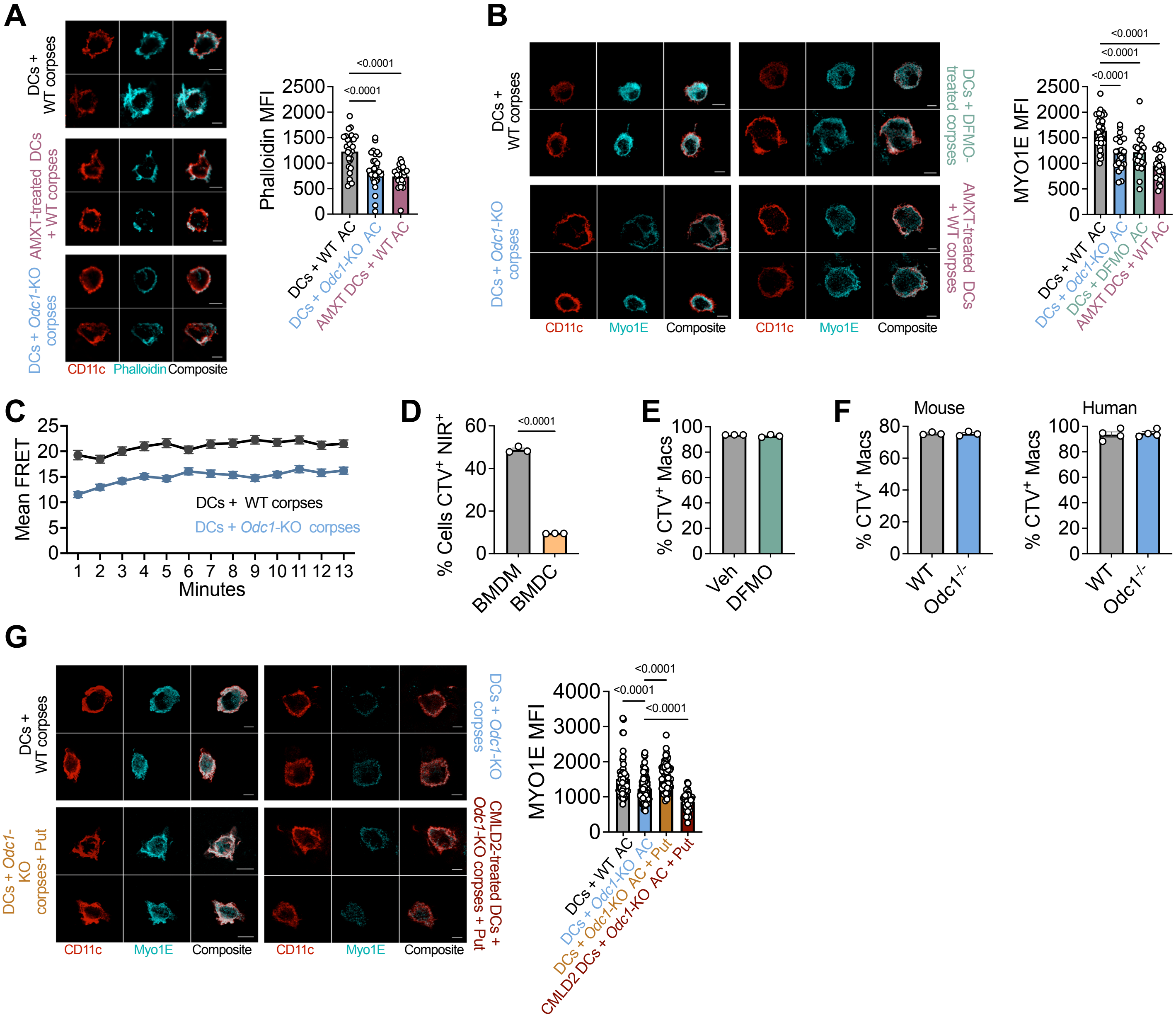
